# Sleep parameters in a premature aging mouse model

**DOI:** 10.64898/2026.12.11.773243

**Authors:** Maria Panagiotou, Tom Deboer

## Abstract

The quality of circadian rhythms and sleep deteriorate in the course of aging, inducing alterations in the overall behavior and physiology of an organism. In the field of sleep research, aging comprises a strenuous, time-consuming and subsequently not profoundly studied area. In the present study, we investigated sleep and the sleep electroencephalogram (EEG) in the Xpg−/− premature aging mouse model (maximum life expectancy: 18 weeks). We conducted continuous 48-h sleep recordings in mice with or without the premature aging phenotype (knockout vs. wildtype, n=6 for each group) at seven and fifteen weeks of age, corresponding to young adult and old age of the Xpg−/− mice respectively. We observed less waking and more non-rapid-eye-movement (NREM) sleep in the first half of the dark period and attenuated REM sleep during the light period, sleep architectural characteristics analogous to naturally aged mice. However, absolute EEG power density in all vigilance states was found to be diminished in the Xpg−/− mice. The latter is not found in normally aged mice, suggesting that sleep quality and brain integrity may be compromised in the Xpg−/− mouse model beyond normal aging. Notably, during the recordings of the mutant mice, torpor-like behavior was observed in the aged group. This mutation is in accordance with an accelerated aging phenotype, as far as sleep architecture is concerned, however our data suggest a different regulation of these sleep characteristics since XPG deficiency is driving general physiological aging into a condition, not seen in the naturally aged mice.

## Introduction

Almost all species have developed an endogenous circadian clock with a period of approximately 24 hours, which in mammals, is located in the suprachiasmatic nucleus of the anterior hypothalamus (Saper, 2013). In addition to regulation by the internal biological clock, sleep is regulated by a homeostatic process which is dependent on prior waking and sleep (Borbély et al., 2016; Achermann & Borbély, 2017). Aging is associated with a deterioration of circadian rhythms in physiology and behavior which is accompanied by a decrease in circadian amplitude (Farajnia et al., 2012, 2014). In parallel, it has been demonstrated that aged mice, compared to young mice, sleep more during the dark period and show an increase in slow-wave-activity in non-rapid-eye-movement (NREM) sleep, a marker of the homeostatic sleep process (Welsh et al., 1986; Colas et al., 2005; Farajnia et al., 2012; Hasan et al., 2012; Banks et al., 2015; Panagiotou et al., 2017; McKillop et al., 2018).

One theory on aging supports the idea that active free radicals, normally produced in the organism, damage the cellular components, ultimately leading to cell death and tissue dysfunction resulting in an aging phenotype (Forman, 2016). DNA is one target of these oxidants and it has recently been shown that DNA repair mechanisms are important factors to slow down the aging process (Valco et al., 2007). Although naturally aged animals comprise the first choice in aging research, there is a need for successful shorter timespan studies, since naturally aged laboratory rats and mice live for approximately two years. Therefore, several animal models with defects have been developed that have a shorter life expectancy (Vermeij et al., 2016). Such models can help to identify the molecular basis for specific aspects of age-related phenomena. A defect in one particular nucleotide excision repair protein can lead to a defect in transcription-coupled repair and/or global-genome repair pathways (Vermeij et al., 2016). These models recapitulate the human xeroderma pigmentosum (XP) syndrome; in most cases, animals with complete deficiency of XP complementation Group G protein (XPG) have a very short life span and display segmental progeria without developing tumors (Harada et al., 1999; Barnhoorn et al., 2014).

In the current study, we investigate sleep and the sleep electroencephalogram (EEG) in a Xpg^−/−^ premature aging mouse model, in order to test its validity towards a potential future replacement for aging studies in sleep research as well as to test which aspect of age-related sleep disorders is determined by deficits in DNA repair.

## MATERIALS AND METHODS

### Animals

For the experiments, XPG knockout mice (Xpg^−/−^, n=6) and age-matched wild type littermates (Xpg^+/+^, n=6) (Erasmus University Medical Center, Rotterdam, the Netherlands) were used. Xpg^−/−^ mice were obtained by crossing Xpg^+/−^ mice with a pure C57BL6J and pure FVB backgrounds to yield Xpg^−/−^ pups with a F1 C57BL6J/FVB hybrid background. The generation, genotyping and characterization of Xpg^−/−^ mice has been previously described in detail (Barnhoorn et al., 2014). Mice were group housed under controlled conditions (12:12 h light:dark cycle; lights on at 10:00) with food and water *ad libitum* in a temperature controlled room (20-23°C). At the age of approximately six weeks, when surgeries were conducted, mice were individually housed.

All animal experiments were approved by the Animal Experiments Ethical Committee of the Leiden University Medical Centre and Erasmus Medical Center of Rotterdam (the Netherlands) and were carried out in accordance with the EU Directive 2010/63/EU on the protection of animals used for scientific purposes.

*Note:* The data reported in the current manuscript were collected earlier and originally written up as part of the PhD thesis in 2020. Link to the institutional repository: https://scholarlypublications.universiteitleiden.nl/handle/1887/87898?rep=01&m=9940740675302711#page=227.

### Surgeries

Under deep anesthesia (Ketamine 100 mg/kg; Xylazine 10 mg/kg; Atropine 1 mg/kg), EEG recording screws (placed above the somatosensory cortex and cerebellum) and electromyogram (EMG) electrodes (placed on the neck muscle) (Plastics One, Roanoke, VA) were implanted as described previously (Deboer et al., 2013; Panagiotou et al., 2017, 2018). The wire branches of all electrodes were set in a plastic pedestal and fixed to the skull with dental cement. The mice were allowed 10 days to recover.

### EEG and EMG recordings

The EEG and EMG were recorded with a portable recording system (PS 1 system, Institute of Pharmacology and Toxicology, Zurich, Switzerland) as previously described (Deboer et al., 2007, 2013; Panagiotou et al., 2017, 2018). Before each recording, a calibration signal (10 Hz sine wave 300 μV peak-to-peak) was recorded on the EEG and EMG channels. Both signals were amplified, conditioned by analogue filters and sampled at 512 Hz. The signals were filtered through a digital finite impulse response filter and stored with a resolution of 128 Hz. EEG power spectra were computed for consecutive 4-s epochs by a FFT routine within the frequency range of 0.25-25.0 Hz.

To record the EEG and EMG, animals were placed into experimental chambers and connected through a flexible cable and a counterbalanced swivel system to the recording setup, where conditions were similar to the home cage. Before starting the experiment, animals were allowed to adjust to the experimental conditions for a week. Subsequently, a 24-h baseline day was recorded, starting at lights on. Additionally, at the start of the second day, six hours of sleep deprivation were conducted by gentle handling, which is a mild intervention in order to induce elevated sleep pressure conditions (Huber et al., 2000; Deboer et al., 2013; Panagiotou et al., 2017, 2018). EEG and EMG were recorded continuously during sleep deprivation and, subsequently, for 18 hours to investigate sleep characteristics after sleep deprivation. Recordings were performed in all mice at the age of seven weeks (considering at this phase the mice as ‘‘young’’) and they were repeated when mice reached the age of fifteen weeks (considering at this phase the mice as ‘‘aged’’). For comparison to natural aging, 6 and 24 months old naturally aged C57BL/6J mice (n=11 and n=9 respectively) were also used in identical experimental and housing conditions (*data previously obtained from* Panagiotou et al., 2018). In the current study, the results of the baseline recordings are being reported and discussed.

### Data analysis and statistics

Three vigilance states (Waking, NREM sleep and REM sleep) were scored offline in 4s epochs by visual inspection of the EEG and EMG signals as well as EEG power density in the slow-wave range, as described previously (Tobler et al., 1997; Huber et al., 2000; Deboer et al., 2013; Panagiotou et al., 2017). For each epoch, the EEG power density in the delta (0.75-4.0 Hz) and theta band (6.25-9.0 Hz) and the integrated EMG value were graphically displayed on a PC monitor to enable scoring of the different vigilance states. The vigilance states were expressed as a percentage of artifact-free recording time. Epochs with artifacts were excluded from the subsequent data analysis of the power spectra, but vigilance states could always be determined. Number of episodes were computed in each vigilance state that were partitioned into ten exponentially increased duration bins from 4s to >1024s (Franken et al., 2000; Tobler et al., 1997; Franken et al., 1999; Panagiotou et al., 2017; Panagiotou and Deboer, 2019). Two-way ANOVA was performed to investigate potential alterations on vigilance states, vigilance state episode frequency, EEG power density with main factors ‘group’ (mutant/age), ‘Light-Dark’, ‘time of day’, ‘episode frequency bin’, ‘EEG frequency bin’, followed by paired and unpaired post-hoc Bonferroni-corrected student’s t-tests.

## RESULTS

### Sleep architecture

Young and aged Xpg^−/−^ mice showed less REM sleep during both the light and dark periods, as compared to age-matched wild type mice, and particularly during the light period, aged Xpg^−/−^ mice showed the lowest REM sleep levels compared to both the young mutant group and the wild type mice (Fig. 1, REM sleep: Two-way ANOVA, with factors ‘group’ and ‘Light-Dark’ p<0.0001 and interaction p=0.0072 and One-way ANOVA for 24-h BL: factor ‘group’ p<0.0001). Although the distribution of waking and NREM sleep was altered across the day, 12-h light and 12-h dark values, as well as 24-h values did not differ among the groups.

**Figure 1:**
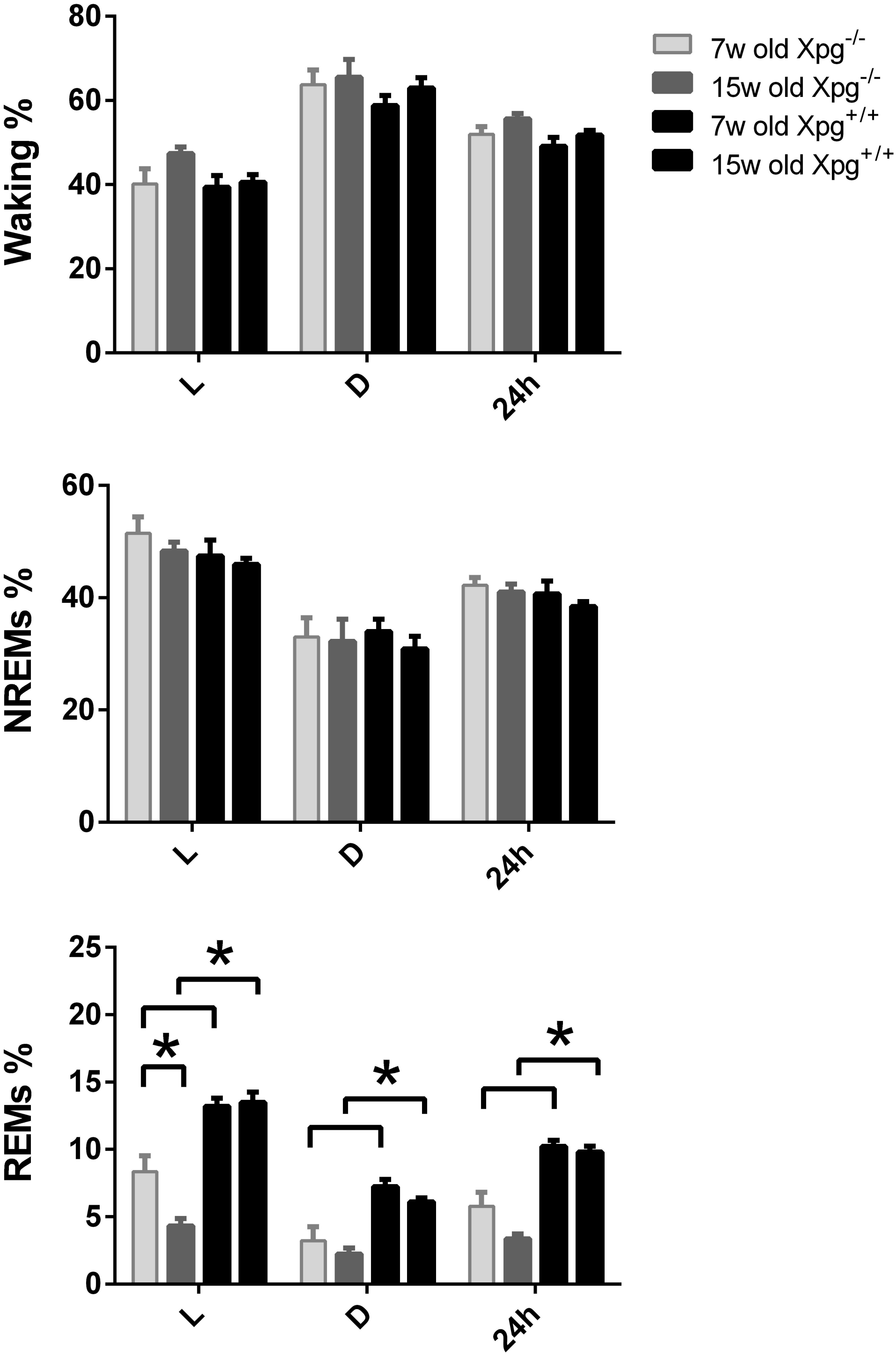
12-h Light-Dark and 24-h vigilance state distribution (Waking, NREM sleep, REM sleep) of young and aged Xpg^−/−^ mice (n=6) and age-matched wild type mice (Xpg^+/+^, n=6). Recordings were performed at the age of 7 weeks (young) and were repeated at 15 weeks (aged) for both knockout and wild type mice. Asterisks indicate significant differences between groups (post-hoc unpaired t-tests with Bonferroni multiple comparisons correction, p<0.05 after significant ANOVA main factors ‘group’ and ‘Light-Dark’).

Across the 24-h recordings, 2-h values showed differences among the groups, with the old Xpg^−/−^ mice being less asleep and more awake at the end of the light period, and more asleep and less awake at dark onset compared to both the young Xpg^−/−^ mice as well as their age-matched wild type mice (Fig. 2) (Two-way ANOVA, interaction factors ‘group*time of day’, *Waking:* p<0.0001 with factors ‘group’ p=0.0461 and ‘time of day’ p<0.0001, *NREM sleep:* p<0.0001 with factors ‘group’ p=0.2604 and ‘time of day’ p<0.0001). Both the young and old Xpg^−/−^ mice had significantly less REM sleep throughout the whole light period compared to the wild type mice, with the aged Xpg^−/−^ mice showing the lowest REM sleep levels (Two-way ANOVA, interaction factors ‘group*time of day’, *REM sleep:* p<0.0001 with factors ‘group’ and ‘time of day’ p<0.0001).

**Figure 2:**
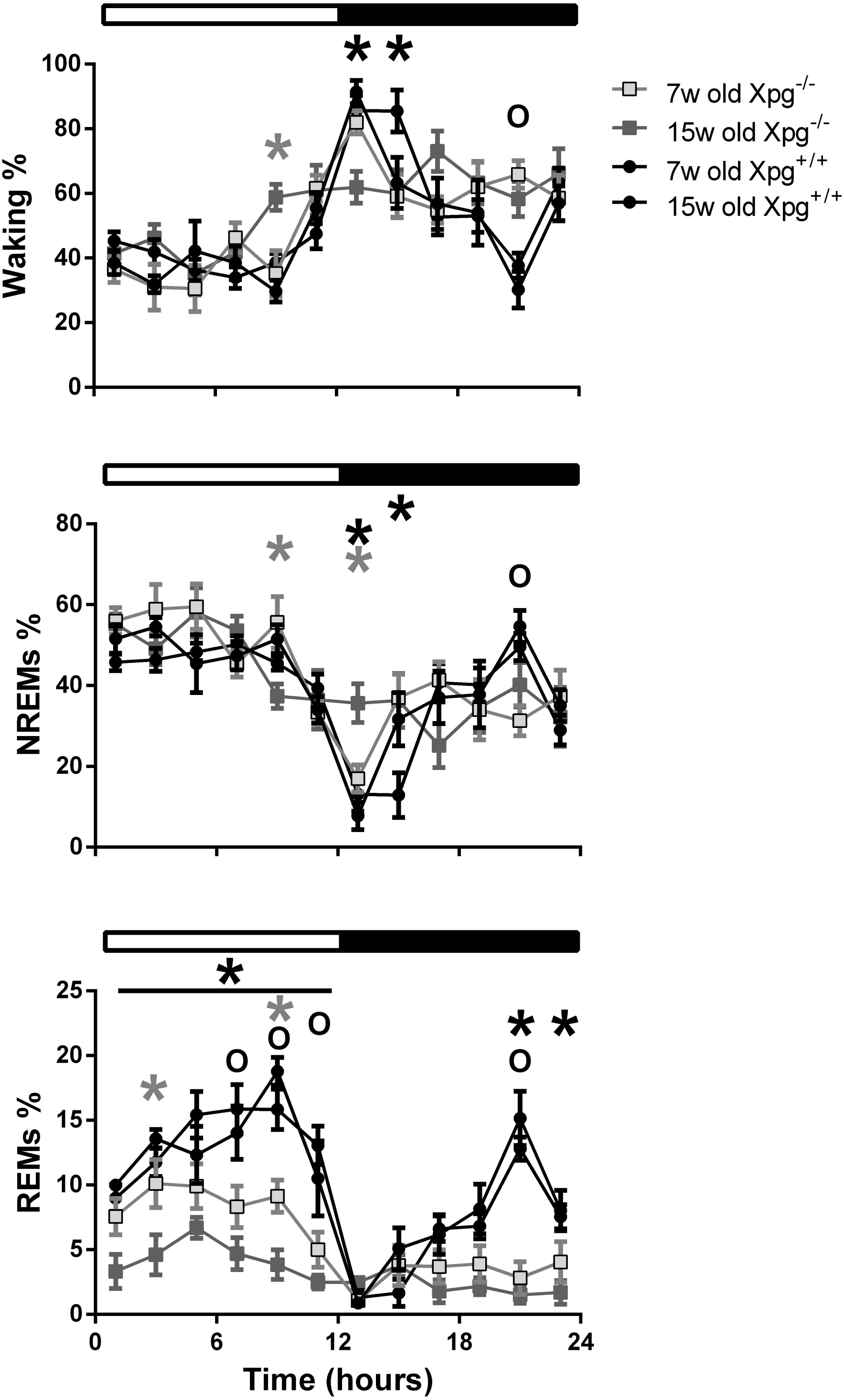
Time course of vigilance states (Waking, NREM sleep, REM sleep) for continuous 24-h recordings of young and aged Xpg−/− mice (n=6) and age-matched wild type mice (n=6). Lines connect 2-h mean values (±SEM) of waking, NREM and REM sleep. The black and white bars above each graph indicate the light-dark cycle. Gray asterisks indicate significant differences between young and aged Xpg−/− mice, black asterisks indicate significant differences between aged Xpg−/− mice and their age-matched wild type mice and circles significant differences between young Xpg−/− mice and their age-matched wild type mice (post-hoc unpaired t-tests with Bonferroni multiple comparisons correction, p<0.05 after significant ANOVA main factors ‘group’ and ‘time of day’).

In order to investigate whether the Xpg^−/−^ premature aging mouse model demonstrates similar characteristics to naturally aged mice, we compared the data in the current study to sleep architectural data obtained previously from naturally aged C57BL/6J mice (6 and 24 months old) (Panagiotou et al., 2018) (Fig. 3). Aged Xpg^−/−^ mice shared similar sleep characteristics to 24 months old C57BL/6J mice during the dark period in waking, NREM and REM sleep. In the light period, however, differences emerged between the mutated aged and the naturally aged mice (Two-way ANOVA, interaction factors ‘group*time of day’, *Waking:* p=0.1047 with factors ‘group’ and ‘time of day’ p<0.0001, *NREM sleep:* p=0.1979 with factors ‘group’ p=0.0001 and ‘time of day’ p<0.0001, *REM sleep:* p<0.0001 with factors ‘group’ and ‘time of day’ p<0.0001). Particularly, at the end of the light period the aged Xpg^−/−^ mice were more awake and they showed overall a lower amount of REM sleep during the 12-h light period compared to naturally aged 24 months old mice. Interestingly, the sleep patterns of the young Xpg^−/−^ mice were very similar to the 6 months old C57BL/6J mice (Fig. 3, right panels). A small difference was only noted at the end of the light period, in which Xpg^−/−^ mice were more awake (Two-way ANOVA, interaction factors ‘group*time of day’, *Waking:* p=0.0006 with factors ‘group’ p=0.0248 and ‘time of day’ p<0.0001).

**Figure 3:**
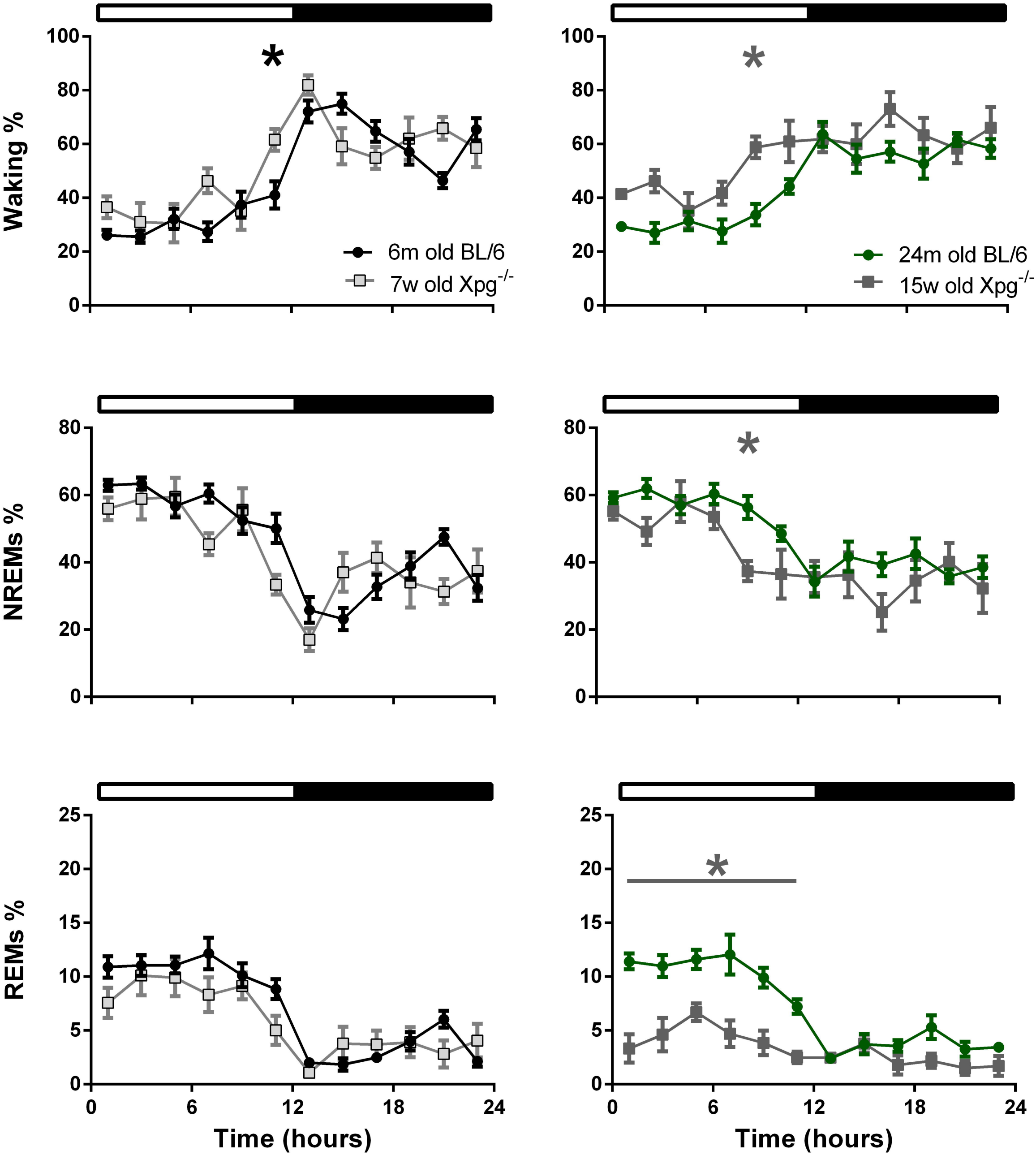
Time course of vigilance states (Waking, NREM sleep, REM sleep) for continuous 24-h recordings of young and aged Xpg−/− mice (n=6) and young control (6 months old, n=11) and naturally aged C57BL/6J mice (24 months old, n=9). Lines connect 2-h mean values (±SEM) of waking, NREM and REM sleep. The black and white bars above each graph indicate the light-dark cycle. Black asterisks indicate significant differences between mutant and naturally aged mice (post-hoc unpaired t-tests with Bonferroni multiple comparisons correction, p<0.05 after significant ANOVA main factors ‘group’ and ‘time of day’).

We additionally computed the number of episodes in each vigilance state that were partitioned into ten exponentially increasing duration bins from 4s to >1024s similar to (Tobler et al., 1997; Franken et al., 1999, 2000; Panagiotou et al., 2017; Panagiotou and Deboer, 2019) (Fig. 4). During both light and dark periods, Xpg^−/−^ mice showed more short waking episodes (of 4s duration in the light and 4-16s duration in the dark) compared to wild type age-matched Xpg^+/+^ mice (Two-way ANOVA, interaction factors ‘group*episode frequency bin’, *Light:* p=0.314 with factors ‘group’ p=0.0062 and ‘episode frequency bin’ p<0.0001, *Dark:* p=0.191 with factors ‘group’ and ‘episode frequency bin’ p<0.0001). Notably, less REM sleep episodes were found in both young and aged Xpg^−/−^ mice compared to age-matched wild type Xpg^+/+^ mice in almost all duration bins (8-128s duration during the light period and 8-32s duration during the dark period) (Two-way ANOVA, interaction factors ‘group*episode frequency bin’, *Light:* p<0.0001 with factors ‘group’ and ‘episode frequency bin’ p<0.0001, *Dark:* p<0.0001 with factors ‘group’ and ‘episode frequency bin’ p<0.0001).

**Figure 4:**
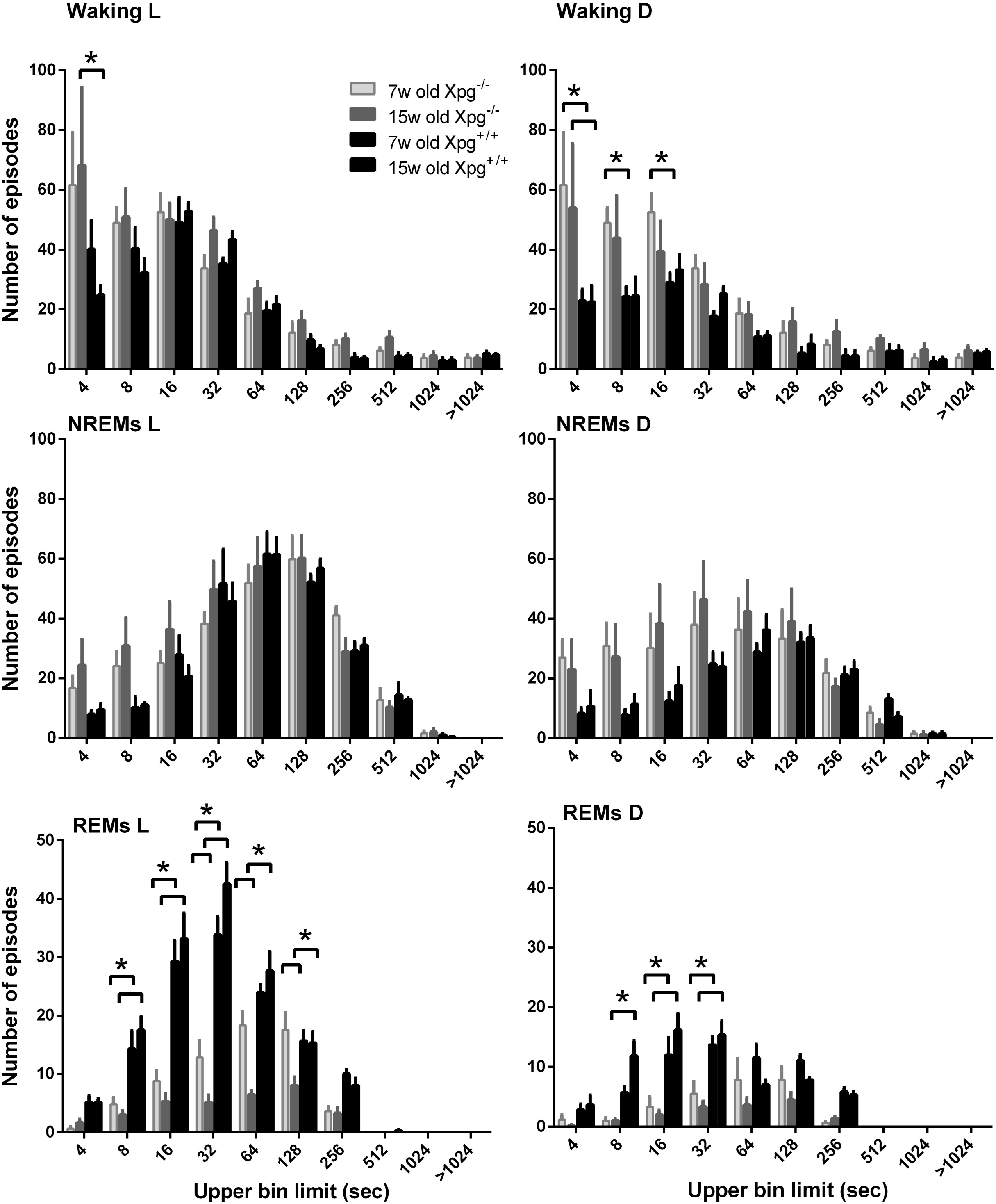
Histogram of vigilance state episodes frequency during the light (L) and dark (D) period. Episodes were partitioned in ten exponentially increased duration bins (upper bin limit from 4 to >1024s) for young and aged Xpg^−/−^ mice (n=6) and their aged-matched wild type mice (n=6) in light and dark periods. Asterisks indicate significant differences between the groups (post-hoc unpaired t-tests with Bonferroni multiple comparisons correction, p<0.05 after significant ANOVA, main effects ‘group’, ‘Light-Dark’, ‘episode frequency bin’).

### EEG power density between 0.5-25 Hz and slow-wave activity in NREM sleep

In order to evaluate whether similarities to normal aging could also be found in the EEG, we computed the absolute EEG power spectra in all vigilance states. Both young and aged Xpg^−/−^ mice showed diminished power density levels in all vigilance states compared to Xpg^+/+^ mice, with aged Xpg^−/−^ mice demonstrating the lowest overall levels (Fig. 5) (Two-way ANOVA, interaction factors ‘group*EEG frequency bins’, *Waking:* p<0.0001, *NREM sleep:* p<0.0001 and *REM sleep:* p<0.0001 with factors ‘group’ and ‘EEG frequency bins’ p<0.0001 everywhere). Additionally, the theta peak frequency in waking and REM sleep was significantly different between young mutant and age-matched wild type mice (*Waking:* 6.67 ± 0.21 Hz. vs. 8.833 ± 0.167 Hz., *REM sleep:* 7 ± 0 Hz. vs. 8 ± 0 Hz., p<0.0001) and between aged mutant and age-matched wild type mice (*Waking:* 5.833 ± 0.167 Hz. vs. 9 ± 0 Hz., *REM sleep:* 6.333 ± 0.21 Hz. vs. 8 ± 0 Hz., p<0.0001). The effects regarding the power spectra show that the quality of the EEG in the Xpg^−/−^ premature aging mouse model is considerably attenuated.

**Figure 5:**
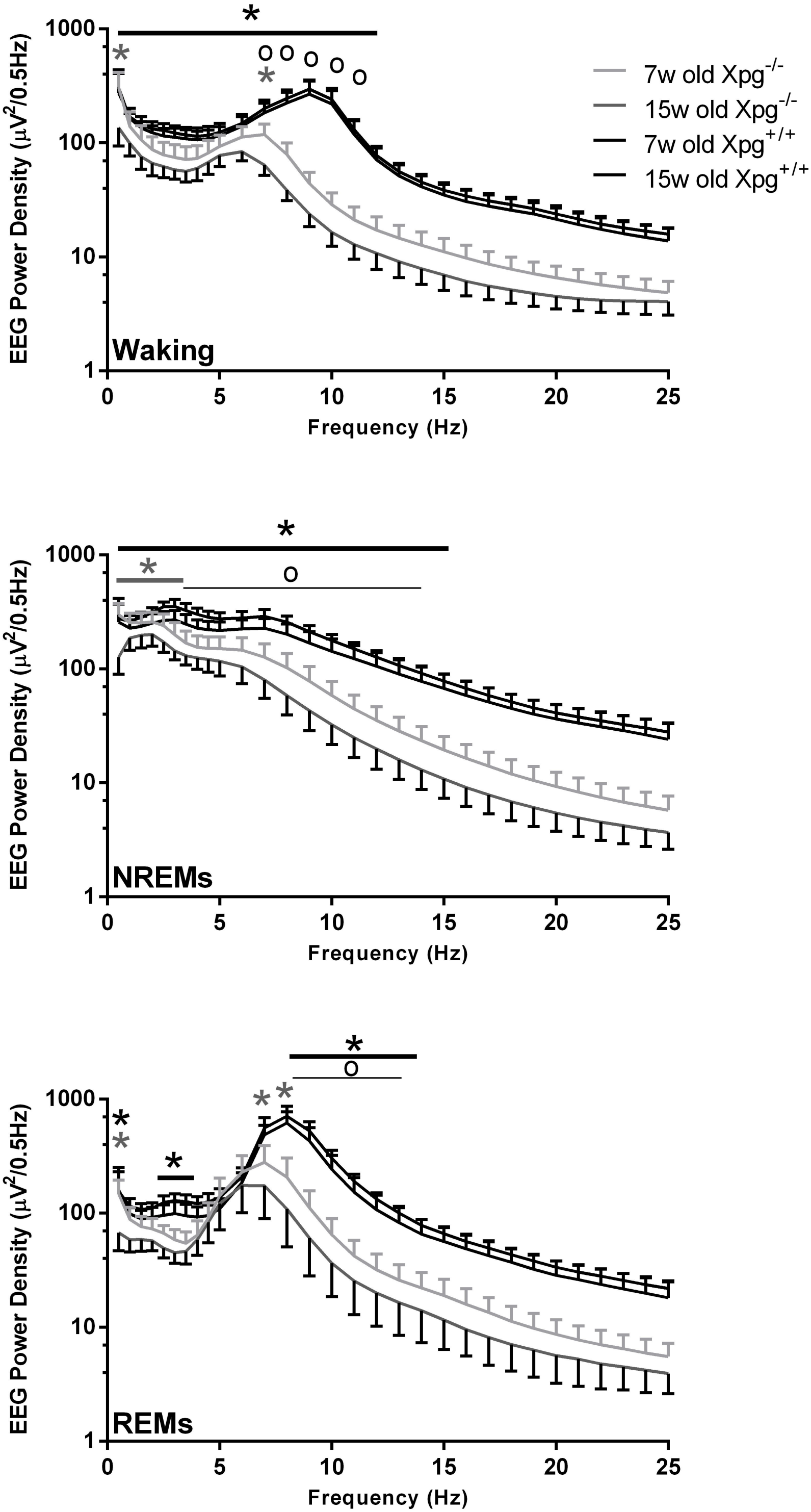
Electroencephalographic (EEG) power density in Waking, NREM and REM sleep for young and aged Xpg^−/−^ mice (n=6) and their aged-matched wild type mice (n=6) (log μV^2^/Hz, 0.5-25 Hz). Gray asterisks indicate significant differences between young and aged Xpg^−/−^ mice, black asterisks indicate significant differences between aged Xpg^−/−^ mice and their age-matched wild type mice and circles significant differences between young Xpg^−/−^ mice and their age-matched wild type mice (post-hoc unpaired t-tests with Bonferroni multiple comparisons correction, p<0.05 after significant ANOVA, main effects ‘group’, ‘EEG frequency bin’).

### Torpor-like state

In the course of the experiments, we encountered a phenomenon in the aged Xpg^−/−^ mice. The recorded data suggested the occurrence of a torpor-like particularly at the end of the dark period, in which hypothermia was evident. The animals were found with low skin temperature (personal observations), and EEG amplitude was markedly reduced (*representative examples in* Fig. 6 and Fig. 7). Similar characteristics were earlier found in the Djungarian hamster, in which EEG was recorded during and after daily torpor (*representative example of a Djungarian hamster in Deboer and Tobler, 1994,* Fig. 8).

**Figure 6:**
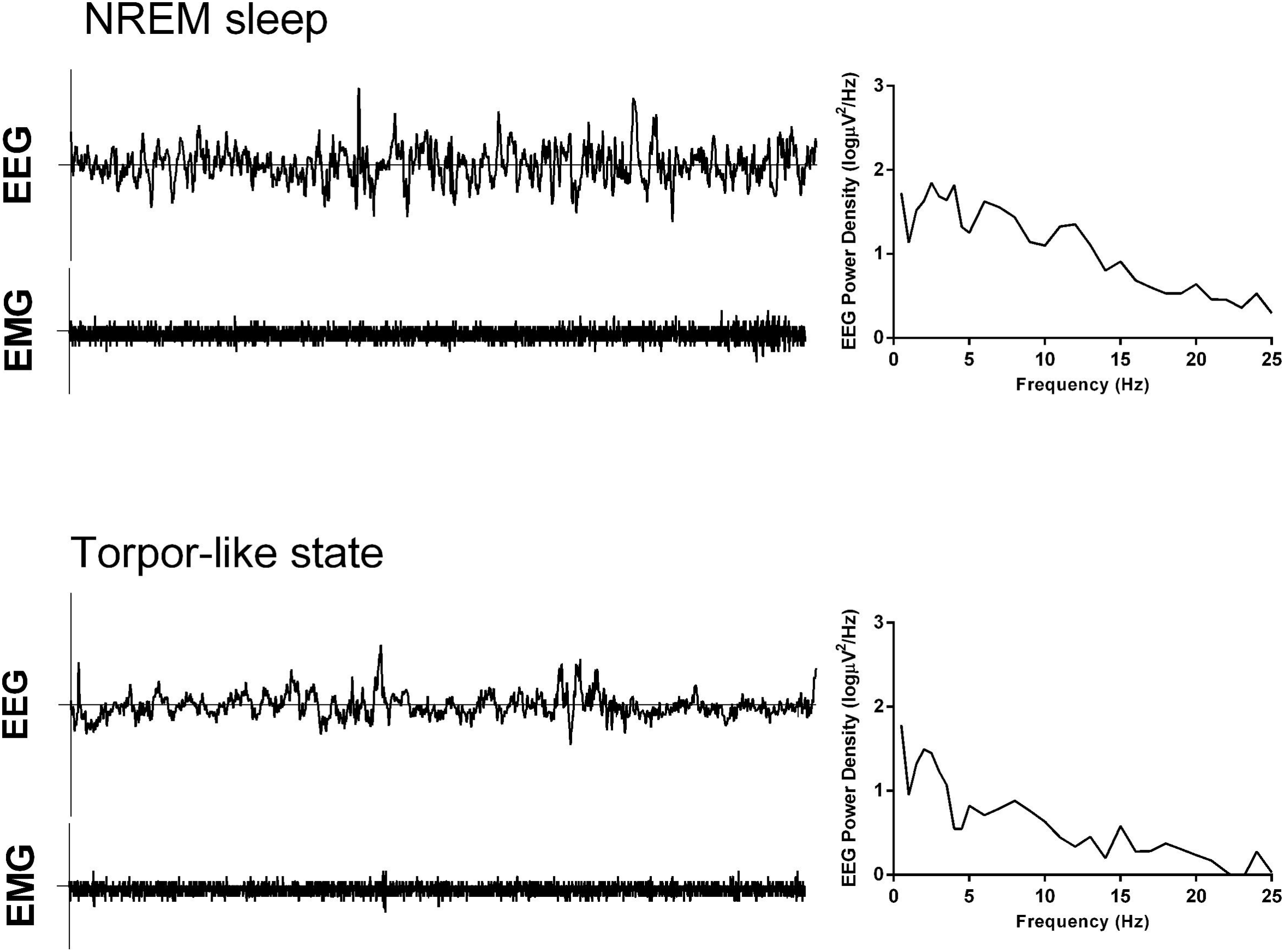
Representative example of raw electroencephalogram (EEG) and electromyogram (EMG) data of an aged Xpg^−/−^ mouse during 16s of non-rapid-eye movement (NREM) sleep and a torpor-like state (left panels) with the corresponding EEG power density spectra (right panels).

**Figure 7:**
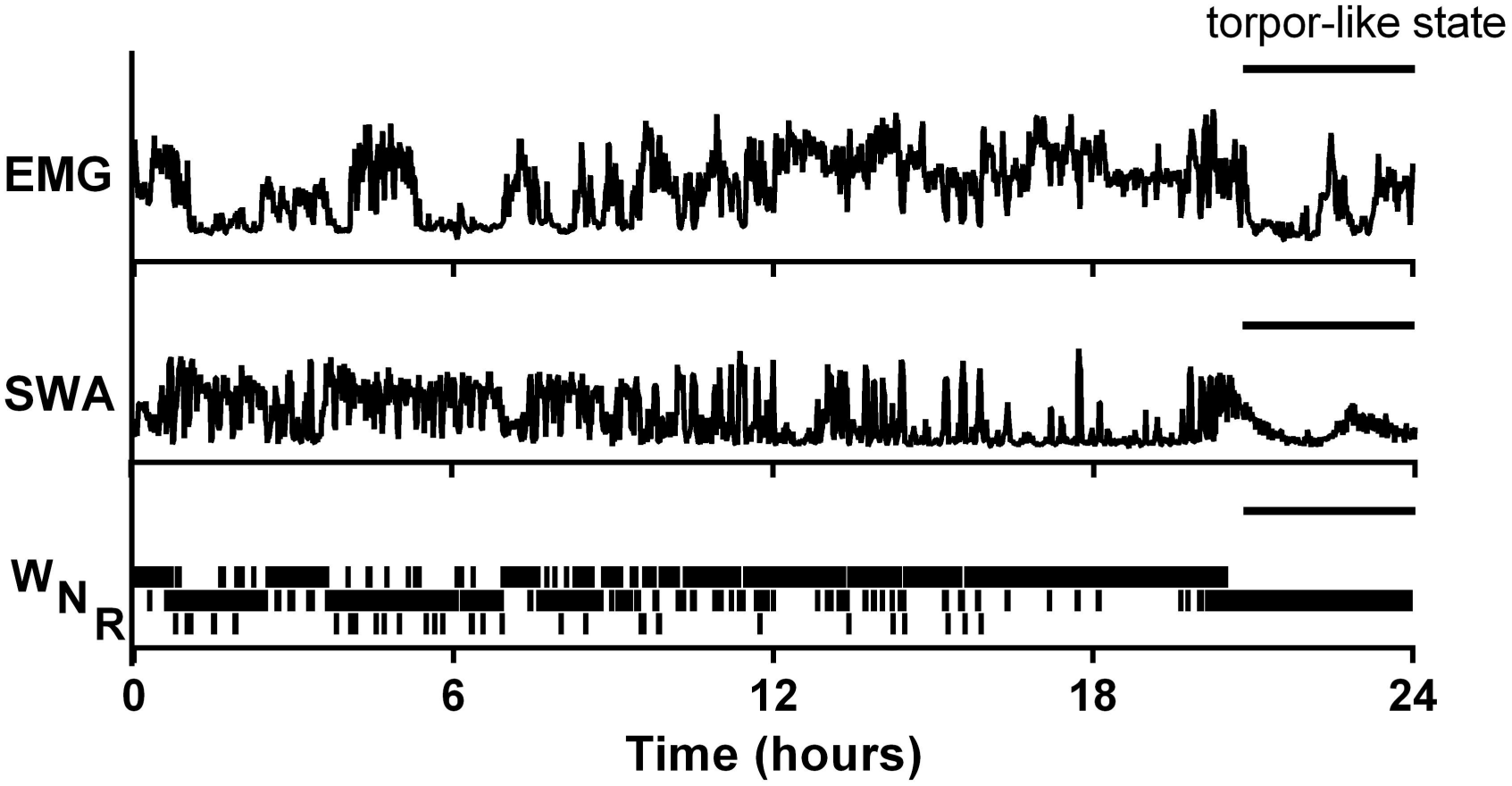
Representative example of an aged Xpg^−/−^ mouse that developed a torpor-like state during the electroencephalogram (EEG) recordings. 1-min average during 24-h recordings of the electromyogram (EMG) with the corresponding slow-wave activity in NREM sleep (SWA, EEG power between 0.5-4.0 Hz) and hypnogram denoting the vigilance state (Waking, NREM sleep, REM sleep). At the end of the dark period, a torpor-like state was noted.

**Figure 8:**
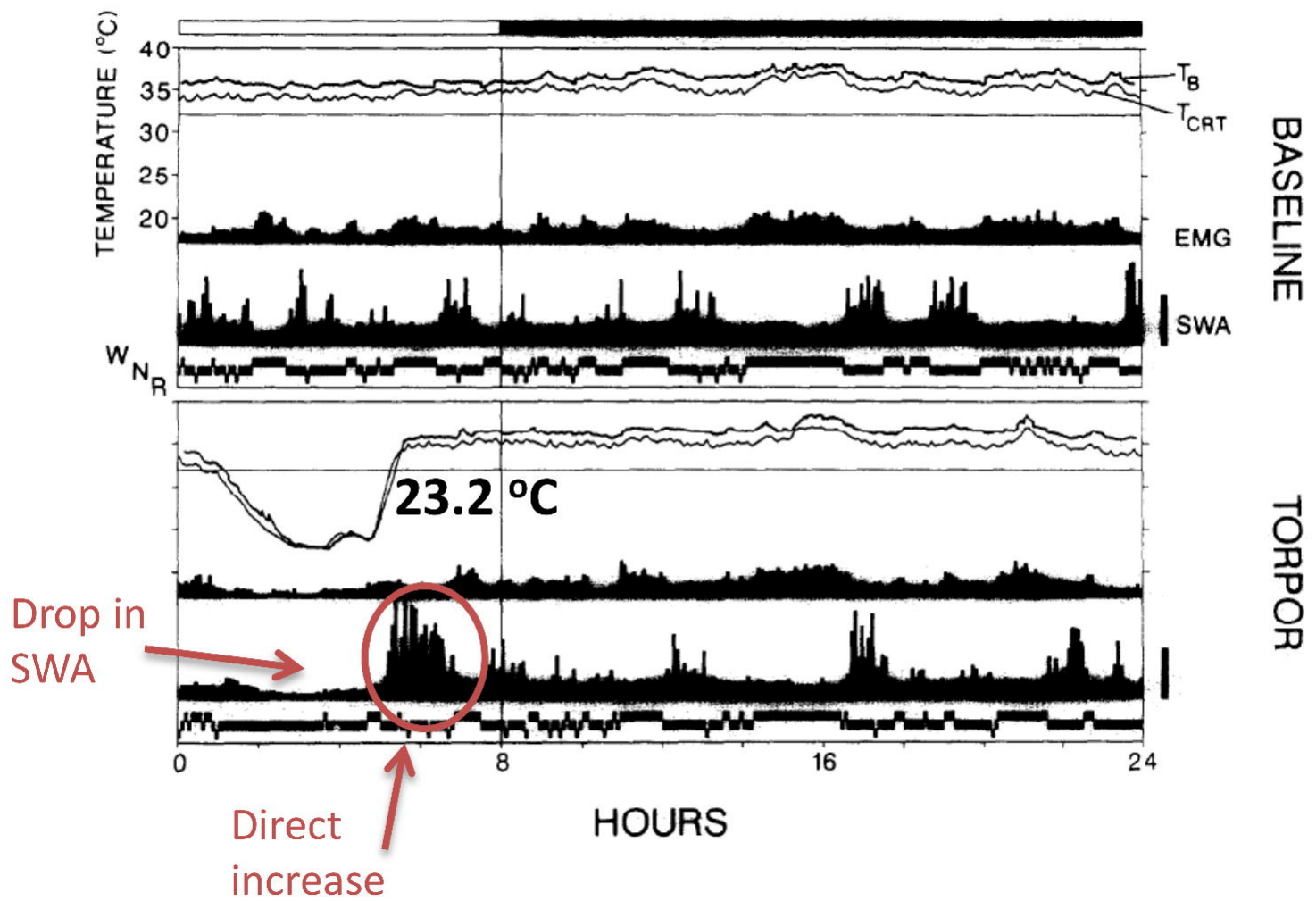
Representative continuous 48-h recordings of body temperature (T_B_), cortical temperature (T_CRT_), electromyogram (EMG), slow-wave activity (SWA) and vigilance states (W:waking, N:NREM sleep, R:REM sleep) of a Djungarian hamster (8:16 Light:Dark) during and after daily torpor (*Adapted from Deboer&Tobler, 1994*).

## Discussion

The complexity of the aging process necessitates a concrete and solid animal model. The aim of the present study was to characterize the sleep parameters of a novel mutant mouse model whose DNA repair deficiency might render it suitable for aging research. We conclude that DNA repair deficiency leads to shared common features with naturally aged mice, regarding the architecture of sleep, consisting mainly of increased NREM sleep in the dark period and a decrease in REM sleep, but not to EEG features. We have thereby identified a mechanistic target likely able to alter sleep, simulating aging characteristics. Nevertheless, an exacerbated aging condition is possibly developed not apparent in naturally aged mice.

Many progeroid characteristics have been clearly reported regarding the Xpg^−/−^ mice, however, a complete picture is still lacking (Barnhoorn et al., 2014). At late embryonic stage, as earlier elaborately described, Xpg^−/−^ mice have the same size and weight as wild type and heterozygote littermates (Barnhoorn et al., 2014). In contrast, after birth, they show reduced growth and weight gain compared to controls, and stop growing at 6-8 weeks when their body weight is about 70% of that of wild type littermates. From 10-11 weeks, body weights declines and the Xpg^−/−^ mice become progressively cachectic, where at 14 weeks all Xpg^−/−^ mice are severely runted, with natural death in the following weeks (up to 18weeks) (Barnhoorn et al., 2014). In the current study, in order to explore sleep in the Xpg^−/−^ mouse model, we performed EEG and EMG recordings in mice at the age of 7 and 15 weeks. Since these mice stabilize their full growth at the age of 6-8 weeks, recordings at that age were considered comparable to young adult. To characterize sleep in mice with fully expressed aging features, we repeated the recordings at the age of approximately 15 weeks. Although the background of Xpg^−/−^ mice is two-fold, having crossed Xpg^+/−^ mice with a pure C57BL/6J and pure FVB backgrounds, only data for young and aged C57BL/6J mice (as obtained in Panagiotou et al., 2018) as well as young FVB mice (Hsiao et al., 2013) have been documented, whereas experiments regarding aged FVB mice are lacking. Therefore, in the present study, we compared the data from the Xpg^−/−^ mice to naturally aged C57BL/6J mice. We found that aged Xpg^−/−^ mice show sleep architectural characteristics similar to naturally aged mice that differed from both young Xpg^−/−^ and their age-matched wild type littermates. They consisted of increased NREM sleep in the dark phase and decreased REM sleep during the light phase, similar to naturally aged mice (Panagiotou et al., 2017; Mckillop et al., 2018). Albeit the similarities, the decreased amplitude of the 24-h vigilance state rhythm of the aged Xpg^−/−^ mice led to increased wakefulness at the end of the light period and a lower overall amount of REM sleep during the 12-h light period compared to 24 months old C57BL/6J mice, likely exacerbating an aging phenotype. When compared to 6 months old C57BL/6J mice (Fig. 3), young Xpg^−/−^ mice showed very similar sleep-wake patterns, validating their young nature as far as sleep architecture is concerned.

In contrast to sleep architecture, EEG power density spectra in waking, NREM sleep and REM sleep were found to be clearly attenuated in both Xpg^−/−^ mice age groups. These EEG features in Xpg^−/−^ mice distinctly deviate from those in naturally aged mice (Panagiotou et al., 2017; Mckillop et al., 2018). In the Xpg^−/−^ mice, there is an overall reduction in all prominent frequencies of the EEG. In contrast, in naturally aging mice the EEG changes differently, with increased EEG activity in the slow-wave range during NREM sleep, and decreased theta activity, particularly during waking (Panagiotou et al., 2017; Mckillop et al., 2018). Since the EEG has been characterized as a window on the brain, and alterations in the EEG may show attributes in the direction of neuronal network integrity (Vyazovskiy et al., 2011, Panagiotou et al., 2017, 2018), the EEG features of Xpg^−/−^ mice likely reflect deterioration of cortical network integrity at the young age of seven weeks. Interestingly, it has been shown that the cerebellum of the Xpg-deficient mice demonstrates a large number of atrophic Purkinje cells, with smaller and shorter dendritic trees than their wild type littermates as early as 4 weeks of age (Barnhoorn et al., 2014). In addition, the amount of apoptotic cells has shown a significant increase in both the cerebrum and the cerebellum at 4 as well as 14 weeks of age (Barnhoorn et al., 2014). These findings may explain the overall lower activity in the EEG power density spectra, found in the young Xpg^−/−^ mice. Therefore, regarding the EEG parameters, although a further decrease in the power was noted in aged Xpg^−/−^ mice compared to young, our data show a phenotype in Xpg^−/−^ mice distinctly different from what was found in naturally aging mice.

The lower power density and also the slower theta frequency could also be caused by a reduction in body temperature (Deboer and Tobler, 1995, 1996). Interestingly, during the recordings a torpor-like state was found in some of the aged Xpg^−/−^ mice. The animals had a reduced body temperature, a reduced EEG power density, and it seemed that the EEG was slower, similar to the features observed in spontaneous torpor (Deboer and Tobler, 1994, 1995). Generally, mammals, naturally entering torpor, cope with harsh environmental conditions (i.e. food scarcity and/or cold exposure) by reducing their core body temperature and their metabolic energy requirements (Melvin and Andrews, 2009). However, the exact mechanisms regarding torpor still remain largely unknown (Geiser, 2004; Krauchi and Deboer 2010). A recent study could evoke a torpor-like state in a non-hibernating rat with pharmacological intervention (Dupone et al., 2013). Additionally, studies have shown that C57BL/6 mice can enter a torpor-like state after hours of fasting (Swoap et al., 2009). In relation to aging, the finding that in outbred mice (HaZ:ICR) torpor was observed during the last two weeks of their life (Weinert et al., 2010) may be of special importance. The same study showed that body temperature between these torpor bouts was considerably lower than normal body temperature. If the latter also occurs in Xpg^−/−^ mice, this may explain the slower theta peak frequency during REM sleep and waking, which is known to be temperature dependent (Deboer and Tobler, 1995). The data suggest that Xpg^−/−^ mice show metabolic changes which result in decreased body temperature and the occurrence of torpor bouts similar to mice which are at the very end of their natural live. The extremely small size of the Xpg^−/−^ mice, in congruence with severe motor deficits and muscle weakness, as well as progressively developed neurological symptoms (Barnhoorn et al., 2014), likely contributed in the induction of the torpor-like state. Since torpor may be induced owing to survival issues or in case of adversities in nature, we can deduce that aged Xpg^−/−^ mice experienced an extreme metabolic condition, which is abnormal for most laboratory animals and has therefore, except for one study (Weinert et al., 2010), not been documented before.

## Concluding remarks

A deeper comprehension of the interaction between aging and the circadian clock, as well as the impact of aging on sleep structure and intensity could lead to a direct benefit for the aging population. The use of genetic models with an accelerated aging phenotype could shorten the scientific timespan so as new insights may emerge in the aging field. Here, we show that the Xpg knockout model shares many similar characteristics to naturally aged mice, especially regarding the sleep architecture. Although the DNA repair deficiency, in the currently investigated model, may reveal specific age-related characteristics, the sleep phenotype is partially incomplete. It seems that an exacerbated aging condition is developed, particularly apparent in the sleep EEG and the torpor-like condition induced, usually not seen in naturally aged mice.

## Acknowledgements

We thank Sander Barnhoorn for his technical assistance and Malgorzata Oklejewicz, Gijsbertus T.J. van der Horst, and Johanna H. Meijer for their valuable contributions in experiments and manuscript revisions.

## References

Achermann, P. & Borbély, A.A. (2017) Sleep homeostasis and models of sleep regulation. In Kryger MH, Roth T, Dement WC (eds). Principles and Practice of Sleep Medicine. Elsevier, pp. 377–387.

Banks, G., Heise, I., Starbuck, B., Osborne, T., Wisby, L., Potter, P. et al. (2015). Genetic background influences age-related decline in visual and nonvisual retinal responses, circadian rhythms, and sleep. Neurobiol. Aging, 36, 380–393.

Barnhoorn S, et al. (2014) Cell-autonomous progeroid changes in conditional mouse models for repair endonuclease XPG deficiency. PLoS Genet., 10, e1004686.

Borbély, A.A., Daan, S., Wirz-Justice, A. & Deboer, T. (2016) The two-process model of sleep regulation: a reappraisal. J. Sleep. Res., 25, 131–143.

Colas, D., Cespuglio, R. & Sarda, N. (2005). Sleep wake profile and EEG spectral power in young or old senescence accelerated mice. Neurobiol. Aging, 26, 265–273.

Deboer T, Tobler I. (1994) Sleep EEG after daily torpor in the Djungarian hamster: similarity to the effect of sleep deprivation. Neurosci Lett. 166, 35–38.

Deboer T, Tobler I. (1995) Temperature dependence of EEG frequencies during natural hypothermia. Brain Res, 670, 153–156.

Deboer T, Tobler I. (1996) Natural hypothermia and sleep deprivation: common effects on recovery sleep in the Djungarian hamster. Am J Physiol., 271, R1364–71.

Farajnia S, Michel S, Deboer T, vanderLeest HT, Houben T, Rohling JH, Ramkisoensing A, Yasenkov R, Meijer JH. (2012) Evidence for neuronal desynchrony in the aged suprachiasmatic nucleus clock. J Neurosci., 17, 5891–5899.

Farajnia S, Deboer T, Rohling JH, Meijer JH, Michel S. (2014) Aging of the suprachiasmatic clock. Neuroscientist. 20, 44–55.

Forman HJ. (2016) Redox signaling: An evolution from free radicals to aging. Free Radic Biol Med. 97:398–407.

Geiser F (2004) Metabolic rate and body temperature reduction during hibernation and daily torpor. Annu Rev Physiol, 66, 239–274.

Harada YN, Shiomi N, Koike M, Ikawa M, Okabe M, et al. (1999) Postnatal growth failure, short life span, and early onset of cellular senescence and subsequent immortalization in mice lacking the xeroderma pigmentosum group G gene. Mol Cell Biol, 19, 2366–2372.

Hasan, S., Dauvilliers, Y., Mongrain, V., Franken, P. & Tafti, M. (2012). Age-related changes in sleep in inbred mice are genotype dependent. Neurobiol Aging 33, 195–e13.

Hsiao FC, Liao YH, Tsai LL. (2013) Differential effects of retinal degeneration on sleep and wakefulness responses to short light-dark cycles in albino mice. Neuroscience, 248, 459–468.

Krauchi K, Deboer T. (2010) The interrelationship between sleep regulation and thermoregulation. Front Biosci (Landmark Ed). 15, 604–625. Review.

McKillop LE, Fisher SP, Cui N, Peirson SN, Foster RG, Wafford KA, Vyazovskiy VV. (2018) Effects of Aging on Cortical Neural Dynamics and Local Sleep Homeostasis in Mice. J Neurosci., 38, 3911–3928.

Melvin RG, Andrews MT (2009) Torpor induction in mammals: recent discoveries fueling new ideas. Trends Endocrinol Metab 20, 490–498.

Panagiotou, M., Vyazovskiy, V.V., Meijer, J.H. & Deboer, T. (2017). Differences in electroencephalographic non-rapid-eye movement sleep slow-wave characteristics between young and old mice. Sci. Rep., 7, 43656.

Panagiotou M, Papagiannopoulos K, Rohling JHT, Meijer JH and Deboer T. (2018) How old is your brain? Slow-wave activity in non-rapid-eye-movement sleep as a marker of brain rejuvenation after long-term exercise in mice. Front Aging Neurosci, 10, 233.

Panagiotou M, Deboer T. (2019) Chronic high-caloric diet accentuates age-induced sleep alterations in mice. Behav Brain Res, 362, 131–139.

Saper CB. (2013) The central circadian timing system. Curr Opin Neurobiol, 23, 747–751.

Swoap SJ, Gutilla MJ. (2009) Cardiovascular changes during daily torpor in the laboratory mouse. Am J Physiol Regul Integr Comp Physiol, 297, R769–774.

Tupone, D., Madden, C. J., & Morrison, S. F. (2013). Central activation of the A1 adenosine receptor (A1AR) induces a hypothermic, torpor-like state in the rat. J Neurosci, 36, 14512–14525.

Valko M, Leibfritz D, Moncol J, Cronin MT, Mazur M, Telser J. (2007) Free radicals and antioxidants in normal physiological functions and human disease. Int J Biochem Cell Biol, 39, 44–84.

Vermeij WP, Hoeijmakers JH, Pothof J. (2016) Genome Integrity in Aging: Human Syndromes, Mouse Models, and Therapeutic Options. Annu Rev Pharmacol Toxicol, 56:427–45.

Vyazovskiy VV, Cirelli C, Tononi G. (2011) Electrophysiological correlates of sleep homeostasis in freely behaving rats. Prog Brain Res, 193:17–38.

Weinert, H., Weinert, D., & Waterhouse, J. (2002). The circadian activity and body temperature rhythms of mice during their last days of life. Biological rhythm research, 33, 199–212.

Welsh, D.K., Richardson, G.S. & Dement, W.C. (1986). Effect of age on the circadian pattern of sleep and wakefulness in the mouse. J Gerontol, 41, 579–586.

